# Linking recombination and error correction in Coronavirus replication

**DOI:** 10.64898/2026.12.15.773557

**Authors:** Sarah M. Metzger, Barbara Mühlemann, Kirstin Friedmann, Nicolai Diegmüller, Jenny I. J. Meier, Julian Heinze, Christian Drosten

## Abstract

Coronaviruses combine proofreading by the nsp14 exonuclease (ExoN) with extensive genetic recombination, balancing genome integrity and adaptive potential. ExoN has been implicated in subgenomic mRNA formation, itself a recombination process, but its mechanistic role and any link to genome-level recombination remain unclear. An experimental barrier is the inability to handle ExoN-deficient viruses, due to severe attenuation. Here, we rescued a highly replicative inactivation mutant using a cell culture-adapted SARS-CoV-2, showing that proofreading loss raises mutation frequency 16-fold and accelerates adaptation, yet reduces viable recombinant viruses from 10.7% to 4.3% and yields fewer, more aberrant subgenomic RNA junctions. Reverse genetic manipulation of transcription-regulating sequences guiding template switching revealed that ExoN either corrects mismatches, allowing transcript extension, or causes their loss, depending on mismatch position and duplex stability. We propose separable but linked ExoN functions in proofreading and recombination, with RNA-end accessibility and hybrid persistence during replication complex backtracking determining transcript fate.

## Introduction

Coronaviruses (CoVs), pertaining to the order *Nidovirales*, are a major threat to human and animal health, and global health security. They have large RNA genomes, ranging around 30 kb in length. Genome size allows for considerable functional complexity, including intricate immune evasion strategies and relatively high host plasticity, but it also poses unique challenges to genome maintenance. Nidoviruses have evolved a highly effective proofreading mechanism [1–3]. While this may have allowed for genome expansion beyond the mutational stability threshold of RNA viruses, the resulting increase of replication fidelity may limit their adaptive potential under selective pressure.

Selective pressures in CoV evolution may require adaptation at just a single or at multiple positions, as illustrated by adaptation to different antiviral drugs: With direct-acting antivirals (DAAs), the emergence of a single mutation can be sufficient to confer resistance. In contrast, adaptation that depends on multiple cooperative mutations can be illustrated by host-targeted antivirals (HTAs) [9]. In the absence of homologous recombination, such adaptation is thought to proceed through the stepwise accumulation of mutations across successive generations [10]. This process requires a larger minimum effective population size (N_e_) to maintain sufficient parallel genetic lineages in which these additive mutations can be explored. Increased error frequency may accelerate the process, at the risk of introducing more lethal than beneficial additive mutations. Homologous recombination that combines mutations from parallel population lineages may provide another way to decrease the critical N_e_.

CoVs show extensive homologous recombination, promoting genetic lineage crossover and potentially facilitating rapid adaptation to new hosts [4,5]. Recombination signals have been described in the spike gene and other genomic regions of CoVs relevant to host switching [6,7]. Comparative analyses also documented extensive recombination in the sarbecovirus genus [8]. Moreover, homologous recombination might contribute to genome maintenance by enabling the rescue of lethally mutated genomes. Genetic lineage crossover might allow CoVs to adapt effectively to complex selective pressures on multiple positions of the CoV genome.

Importantly, recombination in CoVs is not restricted to genome-level homologous exchange. CoVs rely on discontinuous transcription as a form of intramolecular recombination for the formation of subgenomic mRNAs (sgmRNAs). Recombination is therefore indispensable for CoV replication [11,12].

The molecular mechanisms of recombination remain partly unresolved. Understanding these mechanisms requires an understanding of the replication–transcription complex (RTC) and its associated proteins. The RTC consists of non-structural proteins (Nsp) 7, 8, and 12, the latter encoding the RNA-dependent RNA polymerase (RdRp). During RNA synthesis, forward translocation of the RTC is energetically favored by incorporation of a correctly Watson–Crick-paired nucleotide. Elongation through duplex RNA is assisted by one of the two RTC-associated nsp13 helicase molecules, which engages the non-template strand of duplex RNA [13,14]. Upon incorporation of a mismatched ribonucleotide, the resulting terminal base pair is energetically disfavored in the RdRp active site. Molecular dynamics simulations show that the mismatched nucleotide can fray toward or into the nucleoside triphosphate (NTP)-entry tunnel, which provides an alternative position for the unpaired nucleotide [15]. This is thought to provide a structural trigger for backtracking of the RTC, which is supported by conformational changes and engagement of the other RTC-associated nsp13 helicase molecule on the downstream single-stranded template RNA [16]. The resulting backward movement of the RTC along the RNA causes the nascent-strand 3′ end to emerge through the NTP-entry tunnel [15]. The relative contributions of specific stimuli and stochastic transitions to backtracking remain incompletely understood [14,16].

Mismatch correction is a specific feature of the CoV RTC. It is accomplished by the N-terminal ExoN domain of nsp14, a DEDDh-family 3′→5′ exoribonuclease, with support by nsp10 [1,3,17,18]. The nsp10–nsp14 complex binds the end of a short double-stranded RNA (dsRNA) substrate containing a terminal mismatch. The mismatched terminal base pair is disrupted, and the 3′-terminal nucleotide of the nascent strand is presented as a single-nucleotide overhang to the ExoN catalytic centre, where the conserved residues D90, E92, E191, H268 and D273 support the metal-dependent hydrolytic reaction [18]. The nsp10–nsp14 complex strongly prefers duplex RNA; however, in one biochemical study, a terminal mismatch did not measurably enhance processing relative to a fully complementary substrate. This suggests that polymerase stalling, backtracking and 3′-end exposure, rather than mismatch recognition by ExoN alone, may trigger mismatch correction [19]. It remains unknown how the substrate is handed from RdRp to ExoN. Hypotheses include activity in trans by another RTC-ExoN complex, as well as dissociation or rearrangements within the RTC-ExoN-dsRNA complex that have not been captured in structures [12,20]. ExoN-mediated degradation proceeds in the 3′→5′ direction until an extension-competent terminus is restored. Backtracking and duplex degradation can extend over several base pairs. Although the RdRp can resume synthesis after excision of the erroneous terminus, the mechanism of this return step remains structurally unresolved [12,19].

In addition to its involvement in error correction, recent genetic studies have also pointed towards an influence of ExoN on transcriptional signatures of recombination. In the betacoronaviruses murine hepatitis virus (MHV) and SARS-CoV-2, disruption of ExoN function through combined active-site substitutions (D89A/E91A in MHV and D90A/E92A in SARS-CoV-2) has been associated with reduced total recombination junction frequency and altered transcript distributions. Although the underlying mechanisms remain unclear, these observations point to a potential role in intramolecular recombination processes that also regulate sgmRNA transcription [21,22].

The viral sgmRNAs are generated through a discontinuous step during synthesis of negative-strand RNA. At defined sgmRNA body transcription-regulatory sequences (TRS-B), the RTC can interrupt continuous synthesis and transfer the nascent strand to the leader TRS (TRS-L), a homologous TRS element close to the genomic 5′ end [11,12,23]. The resulting fused negative-strand sgRNAs subsequently serve as templates for synthesis of the positive-sense sgmRNAs [11,12].

For SARS-CoV and SARS-CoV-2, the canonical TRS sequence is 5′-ACGAAC-3′. Compensatory mutagenesis experiments established that complementarity between the nascent anti-TRS-B and TRS-L is an important determinant of strand transfer, while also showing that primary TRS sequence and sequences flanking the core contribute independently [23]. The mechanism by which encountering a TRS-B causes the RTC to switch to the TRS-L template remains unknown. Complementarity of the TRS and its flanking sequences, local RNA secondary structure, higher-order genome conformation and viral proteins all seem to influence sgRNA output [11,12,23,24].

The structural model of backtracking provides a plausible mechanism for making the nascent anti-TRS-B available for strand transfer. Reverse threading separates progressively more of the nascent 3′ end from the local template and extrudes it through the NTP-entry tunnel [15]. Malone et al. proposed that nsp13-driven backtracking could expose the anti-TRS-B sequence and permit it to anneal to TRS-L [15]. A new priming complex may then form to enable sgmRNA synthesis.

Whereas biochemical and genetic studies of error correction have been done, linking these functions with virus functions, both regarding transcription and viable genome-level recombination, has been hampered by low replication levels observed with ExoN-inactivated virus. Here, we generated an ExoN-inactivated mutant with increased replication fitness by making use of a highly replicative, cell culture-adapted and attenuated SARS-CoV-2. We performed sequential bottleneck passaging and a series of functional recombination assays to reveal how replication fidelity and recombination are mechanistically connected. Using a combination of transcriptome analyses and reverse genetics, we investigate molecular mechanisms underlying homologous and intramolecular recombination in CoVs. Our findings support separable roles of ExoN in facilitating recombination and limiting aberrant transcript accumulation and motivate a model linking RNA-end accessibility and hybrid persistence to the outcome of template switching.

## Results

### Rescue of a viable error-prone virus (nsp14 ExoN-minus) by increasing baseline replication fitness through serial passaging

To understand the contribution of replication errors to SARS-CoV-2 evolvability, we set out to generate a virus mutant with reduced replication fidelity. Using transformation-associated recombination (TAR) cloning, we assembled an infectious clone of SARS-CoV-2 reference strain BavPat1, an early Wuhan lineage B D614G strain (GenBank accession no. MT270101.1). We introduced two mutations into the nsp14 ExoN motif (D90A, E92A).

We failed to rescue viable virus despite repeated attempts, as observed previously by others in similar experiments [25]. We attributed this failure to a critical reduction in replication fitness following loss of ExoN function. To compensate, we sought to increase the baseline replication fitness in cell culture by serial passaging in Vero E6 cells. Over the course of 100 passages, a total of 22 single-nucleotide mutations were fixed (**Supplementary Table S1**). Eighteen of these were nonsynonymous, including two that affected the S1/S2 furin cleavage site (C23549T / P681S, C23552T / R682W). Disruption of this site has been associated with increased replication in cell culture but attenuation and reduced transmission in experimental models [26–28]. We termed the resulting virus SARS-CoV-2 P100A (hereafter P100) and compared its replication with that of the parental virus. Peak titers of P100 were 10^2^- to 10^3^-fold higher than those of the parental virus in Vero E6, A549AT and Calu-3 cells (**Fig. 1A**).

**Fig. 1:**
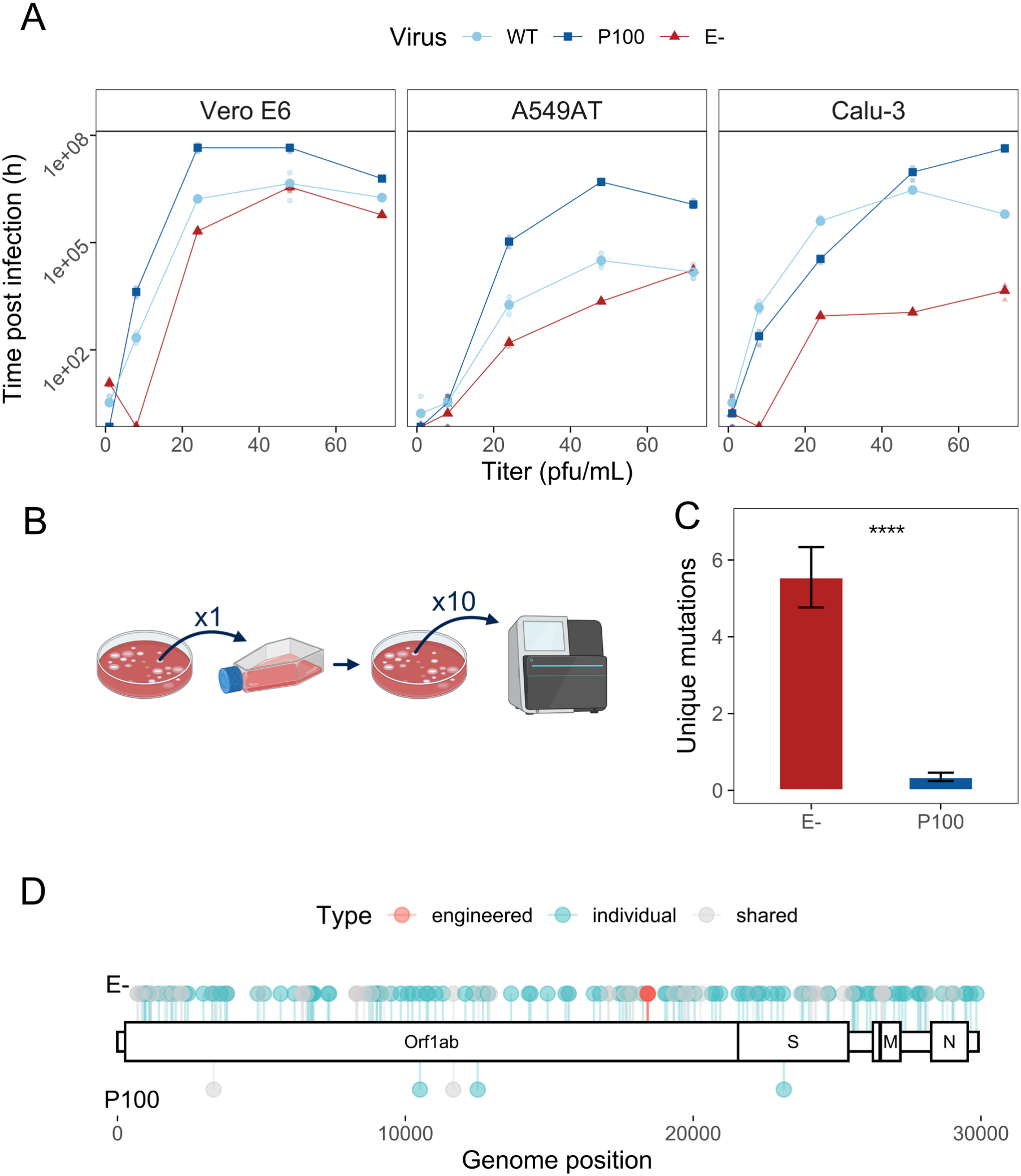
Knock-out of ExoN decreases fitness and replication fidelity. (A) Growth kinetics of P100 (dark blue) and E- (red) compared to lineage B.1 (light blue, Wuhan-like D614G virus) in different cell lines. Large shapes are means, small shapes individual replicates. (B) Schematic overview of the experiment to determine unique mutations per plaque. (C) Unique mutations per plaque for P100 and E-. Bars are means, error bars are standard errors of the mean. Levels of significance: *p<0.05, **p<0.01, ***p<0.001, ****p<0.0001. (C) Distribution of mutations across the SARS-CoV-2 genome. Depicted mutations are cumulated from all 10 analyzed plaques per virus and denoted as lollipops above (E-) and below (P100) the genome schematic. Colors indicate mutations that were unique to one of the plaques (turquoise) or shared by multiple plaques (grey). The engineered mutations in Nsp14 defining E- are depicted as red lollipops.

### Nsp14 ExoN mutation increases replication error frequency in SARS-CoV-2

We generated an infectious clone of P100 and introduced the same ExoN motif mutations as above. Infectious virus was readily rescued from *in vitro*-transcribed RNA. After sequence confirmation and stock preparation, the virus was termed ExoN1-minus (hereafter E-). Comparison of virus growth kinetics with P100 revealed severe attenuation of E-, with peak titers reduced approximately 10^2^ and 10^4^-fold in Vero E6 and Calu-3 cells, respectively (**Fig. 1A**). However, the titer of E- in Vero E6 cells approached that of the original BavPat1 virus before adaptation to cell culture. To compare mutation frequencies in P100 and E-, we subjected freshly rescued viral stocks of P100 and E- to plaque assays with neutral red staining [29]. We picked one plaque per virus for subsequent expansion in Vero E6 cells. Expanded virus was again subjected to a live plaque assay, and ten individual plaques were picked, expanded, and sequenced (**Fig. 1B**). We categorized mutations in the plaques relative to the infectious clones based on their occurrence in one, multiple, or all sequenced plaques. Mutations that occurred in all picked plaques were likely fixed during the first plaque passage. We only considered mutations that were unique to individual plaques to estimate mutation frequencies. We found that the mutation frequency of E- was approximately 16-fold higher than that of P100 (**Fig. 1C**). We also found considerable variability in the number of mutations per plaque, ranging from zero to nine in E- and from zero to one in P100 (**Fig. 1C**). The observed mutations appeared to be randomly scattered across genomes (**Fig. 1D**).

### Error frequency affects neutral and adaptive evolution of SARS-CoV-2

An increased error rate should directly increase the speed and thus decrease the critical N_e_ threshold at which DAA resistance can evolve. In contrast, N_e_ thresholds should remain higher for HTA resistance even at increased error rates. To test these assumptions, we sought to determine the population bottleneck sizes that permitted the viruses to evolve resistance against Ntv, a DAA acting via inhibition of the viral main protease [30], as well as CsA, an HTA acting via cellular immunophilins and affecting nsp1 and N in CoVs [31,32]. We used defined passage bottleneck sizes in serial cell culture passages as a correlate of Ne. We first infected monolayers of Vero E6 cells with P100, and mock-treated the infected cells or treated them with CsA or Ntv at their respective IC90. We subjected the produced virus to six sequential bottleneck passages under the same treatment conditions, transferring virus from 1, 2, 5, or 10 distinct plaques per passage, in 36 independent passage lines in total (triplicates of 3 treatments x 4 bottleneck sizes). To assess fitness under continued drug selection, the resulting supernatants after six bottleneck passages (P_BN6_) were competed over three population passages under the previous treatment conditions against a non-passaged P100 virus that carried two silent marker mutations at the beginning and end of the genome for qPCR genotyping.

Without drug treatment, passaged virus showed fitness losses more often in passage lines with small bottleneck sizes, whereas fitness gains occurred more commonly in passage lines with larger bottleneck sizes (**Fig. 2A**). Under treatment with CsA, a fitness gain was observed in only one passage line in total, with a bottleneck size of 10. Under Ntv treatment, almost all passage lines gained fitness, indicating that, in this comparison, adaptation under Ntv selection was less constrained by small population bottlenecks than adaptation under CsA selection.

**Fig. 2:**
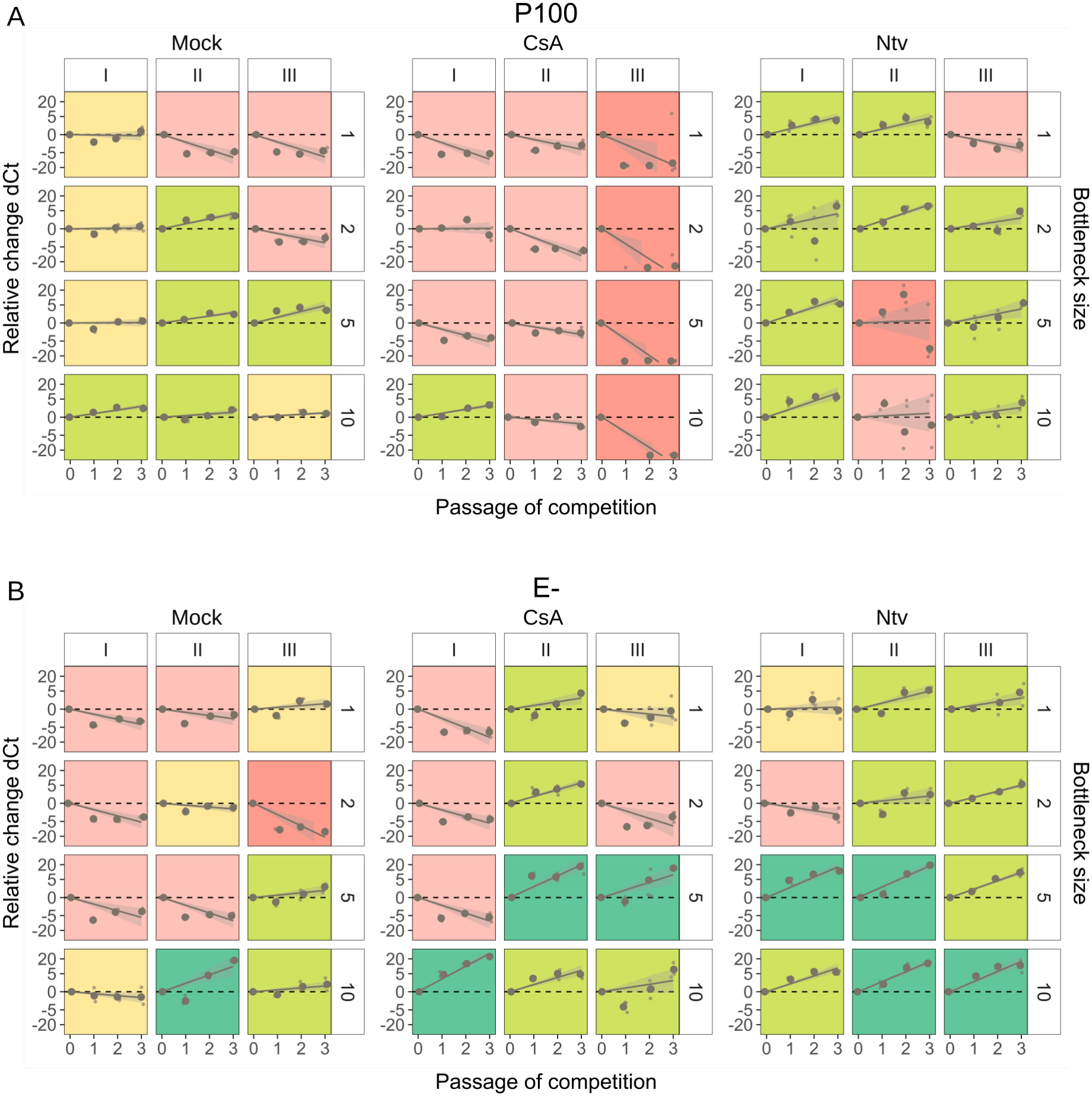
Fitness effect of repeated bottleneck passages on P100 and E- under different conditions. (A) P100. (B) E-. (A) and (B): Viruses were competed against non-passaged viruses across three passages after they had been subjected to 6 subsequent bottleneck passages, with virus from 1 to 10 distinct plaques transferred per passage (indicated through small numbers on the right-hand side of each 3x4 panel). Neutral conditions are labelled “Mock”, treatment with Cyclosporine A (CsA) and Nitrmatrelvir (Ntv) are indicated in the top of each 3x4 panel. Three independent passaging lines (I, II, III) were carried per virus and condition. qPCR was used for genotyping across the three competition passages (small numbers on x-Axes), and data is depicted as the relative change of deltaCt, i.e. the change of the difference of ct-values between non-passaged and bottleneck-passaged virus across the competitive passages. Colors illustrate the degree of fitness loss or gain: dark red = strong fitness loss (loss in dCt of 10 or more), light red = moderate fitness loss (loss of dCt of 2 or more), yellow = neutral (change of dCt between -2 and +2), light green = moderate fitness gain (gain of dCt of 2 or more), dark green = strong fitness gain (gain of dCt of 10 or more).

### Error-prone virus evolves resistance against a host-targeted antiviral at lower effective population size

To determine the role of replication fidelity, we repeated the bottleneck passaging experiment with E-. As with P100, the bottleneck size affected the outcome in the mock-treated condition with fitness gains more common at larger bottleneck sizes (**Fig. 2B**). We found widespread fitness gains in the passage lines that were passaged and competed under Ntv. However, in contrast to P100, we also found fitness gains in 7 out of 12 of the CsA-treated passage lines (**Fig. 2B**). This was indeed the most pronounced change in E- compared with P100. Although E- might acquire epistatic changes at lower N_e_ because of its increased error frequency, we also considered a higher recombination rate, linked or unlinked to error frequency, as a possible explanation. We therefore aimed to directly characterize homologous recombination and its correlation with selection pressure and error frequency.

### Neutral recombination frequency of SARS-CoV-2 in vitro

To establish the baseline frequency of (viable) homologous recombinants in SARS-CoV-2 in the absence of selective pressure, we generated a marker virus by inserting silent marker mutations at the beginning and end of the genome (Nsp1: T93C and A96T; N: T1191A and A1194T), hereafter referred to as P100M. We co-infected sub-confluent Vero E6 cells with P100 and P100M at an MOI of 4 each (**Fig. 3A**). The high MOI was expected to result in double infection of most cells under a Poisson infection model [33]. We collected supernatants 22 hours post infection and subjected these to plaque assays with a solid agarose overlay. We picked and expanded at least 90 individual plaques per sample, extracted RNA, and used real-time RT-PCR to determine the presence or absence of one or both marker mutations. We found that on average, 10.65% of plaques were recombinant as indicated by the presence of only one of the marker mutation pairs and considering that statistically half of the crossovers will occur between P100 and P100 or P100M and P100M, respectively. The position-specific recombination rate was estimated using the Kosambi formula, as applied by Tromas et al. [34] that corrects for multiple crossovers, at 3.72x10^-6^ recombination events per nucleotide, per generation, for P100.

**Fig. 3:**
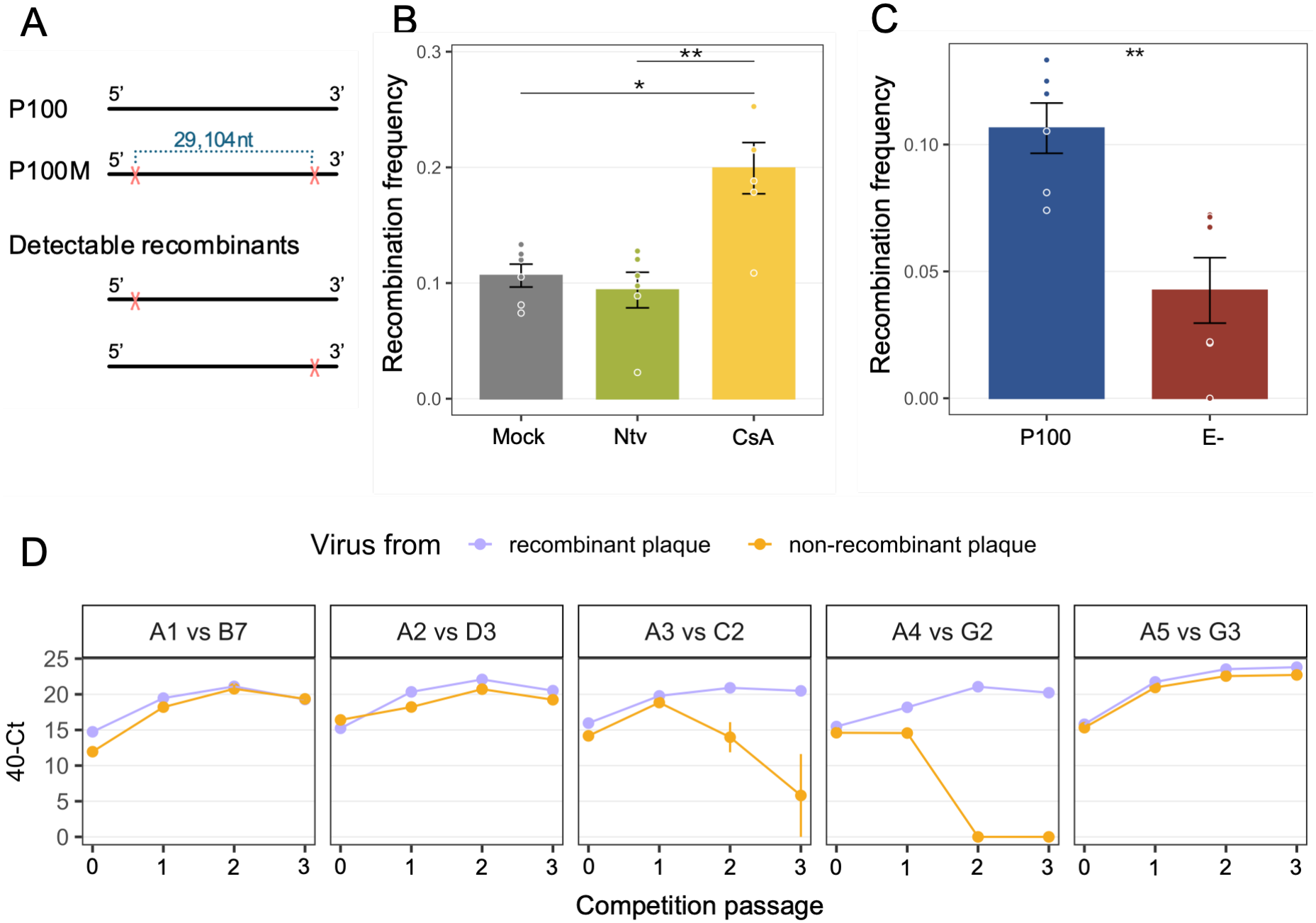
Homologous recombination of SARS-CoV-2 *in vitro*. (A) Schematic overview of viruses used for *in vitro* recombination assays, and detectable recombinants. Marker mutations are depicted by “x”. Recombinants between two marker- or non-marker viruses respectively will not be detected and are mathematically accounted for. (B) Recombination frequency (fraction of recombinant plaques of all plaques) of SARS-CoV-2 under neutral conditions and under treatment with Nirmatrelvir (Ntv) and Cyclosporin A (CsA). (C) Recombination frequency of P100 vs. E- under neutral conditions. (D) Virus from non-recombinant plaques (purple) vs. recombinant plaques (orange) was competed under CsA treatment for 3 passages. qPCR was used for genotyping after every passage; data is depicted as 40-Ct value. (B) and (C): Bars are means, error bars standard deviation, dots individual replicates. Levels of significance: *p<0.05, **p<0.01, ***p<0.001, ****p<0.0001.

### CsA, but not Ntv, leads to selection for recombinant virus within one cell culture passage

To determine whether treatment with antiviral drugs selects for recombinants, we repeated P100/P100M recombination assays under CsA or Ntv treatment at their respective IC90. We collected supernatants 24 h post infection, when titers were similar to the non-treated control wells at 22 h.

Treatment with CsA led to a significant increase in recombinant frequency compared with mock or Ntv treatment (**Fig. 3B**). This might indicate that recombinants had a fitness advantage over their non-recombinant counterparts. To examine this possibility, we competed virus from five recombinant plaques individually against virus from five different non-recombinant plaques. In two of five cases, fitness was increased in virus from recombinant plaques. In the remaining cases, fitness was similar (**Fig. 3C**). This supports the idea that evolution of resistance against CsA is facilitated through recombination.

### ExoN function is required for effective homologous recombination

We next examined the interdependence of error correction and recombination. Recombination might correct some of the lethal errors in error-prone virus replication, in which case a higher recombinant frequency should prevail in viable E- progeny. Alternatively, there might be positive mechanistic links between error frequency and recombination frequency, or recombination might be entirely unaffected by error rate. We engineered an E- marker virus exactly as for P100M and conducted the same recombination assay as above. To compensate for the overall lower fitness of E-, we collected viral supernatants 38 hours post infection, when realtime RT-PCR indicated viral genome concentrations close to those observed in P100. On average, we identified 4.25% of plaques as recombinant (**Fig. 3D**), significantly lower than in P100, corresponding to a recombination rate of 1.47x10^-6^ per site, per generation. This argues against increased viable recombination as a compensatory mechanism in this setting and instead points to a facilitating role of ExoN in recombination, consistent with its previously reported effects on recombination-associated RNA products [21,22].

### ExoN knock-out leads to lower levels of intramolecular recombination with more variable recombination products

To challenge the hypothesis of a mechanistic involvement of ExoN in recombination, we analyzed subgenomic recombination products, following the rationale that these may share molecular mechanisms with viable homologous recombinants, while their detection does not require recovery of infectious progeny [21].

To evaluate the abundance and quality of subgenomic recombination products through sequencing, we infected monolayers of Vero E6 cells with P100 or E-, respectively. At ∼70% CPE, we lysed the cells and isolated the total RNA. RNA was then subjected to Illumina sequencing. We used the ViReMa algorithm [35,36] to identify reads with putative recombination junctions defined as gaps of at least five base pairs in length, with a continuous genome match of at least 25 base pairs on either side of the gap. We calculated total junction frequency and unique junction frequency and found a lower abundance but higher diversity of recombination junctions in E- compared to P100 (**Fig. 4A and B**).

**Fig. 4:**
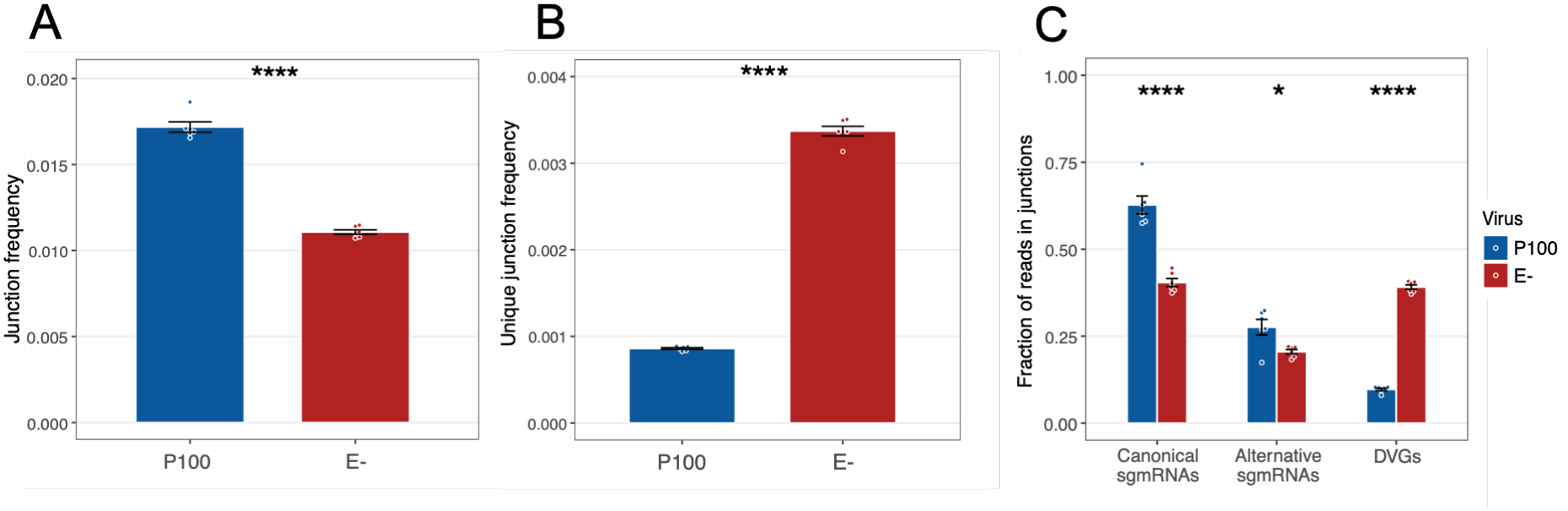
Abundance and quality of subgenomic transcripts in P100 and E-. (A) Junction frequency (reads in junctions divided by all mapping reads) for P100 and E-. (B) Unique junction frequency (number of different junctions divided by all mapping reads). (C) Distribution of reads in junction to canonical sgmRNAs, alternative sgmRNAs, and DVGs.. (A)-(C): Bars are means, error bars standard deviation, dots individual replicates. Levels of significance: *p<0.05, **p<0.01, ***p<0.001, ****p<0.0001.

We next analyzed the quality of recombination products generated by the two viruses. Following the classification used by Gribble et al. [21], we classified detected recombination junctions into DVGs, canonical sgmRNAs, and alternative sgmRNAs. We considered junctions to belong to sgmRNAs if the start position of the junction was in the region of the leader TRS (±30 nt) and the stop position in the region of a body TRS (±30 nt). For each sgmRNA, we designated the most abundant junction type as “canonical” and the other junctions as “alternative”. Junctions not classified as canonical or alternative sgmRNA were classified as DVGs. We found that for E-, a smaller fraction of recombination products was assigned to canonical or alternative sgmRNAs, and a higher fraction were assigned to DVGs compared to P100 (**Fig.4C**).

Thus, we found a reduced frequency of intramolecular recombination products in E-, with higher variability and a relatively higher fraction of defective recombination products. Together with our results on viable recombinants, this suggests that the function of ExoN in recombination is at least twofold: First, it facilitates recombination, as indicated by higher recombination rates in vitro as well as a higher abundance of intramolecular recombination products in sequencing. Second, our data suggest that ExoN has a regulatory function, favoring “correct” junctions such as in sgmRNAs and homologous intermolecular recombination over the more random junctions found in DVGs.

### ExoN function suppresses aberrant transcripts resulting from TRS mispairing

To better understand the recombination-regulatory function of ExoN, we aimed to further elucidate the generation of molecular recombination products. We plotted the start and stop positions of junctions in all sequencing reads (**Fig. 5A and 5B**). For both viruses, the junctions with the highest abundance were those corresponding to the sgmRNAs. Both viruses showed clusters of recombination junctions stretching from the 3′ to the 5′ end of the genome, with an increased frequency of junctions starting at locations 1,850 -2,000 and 6,600 -7,000 as well as junctions ending between positions 25,000 and 30,000. The frequency of these DVG-like junctions was higher in E- than P100.

**Figure 5:**
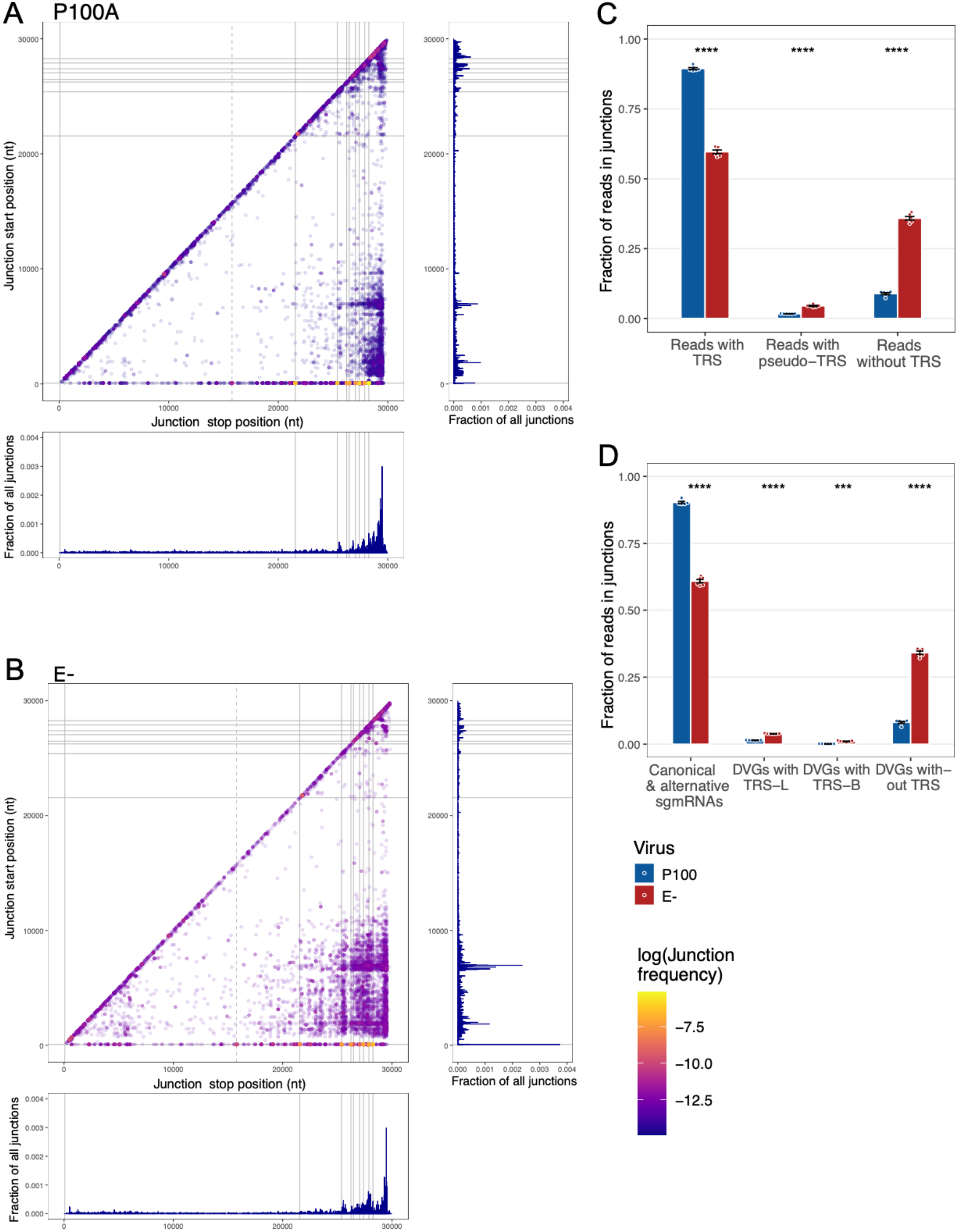
A) Patterns of intramolecular recombination in P100A and ExoN1. (A), (B) The scatter plots show the start (3’) location plotted against the stop (5’) location of all recombination junctions for P100 (A) and E- (B). The color indicates the number of mapped reads represented in a particular junction normalized by the number of mapped reads. Vertical and horizontal lines indicate the locations of the TRS-L and TRS-Bs. The dashed line indicates the location of the mutated pseudo TRS. The histograms show the fraction of all recombination junctions starting (right vertical plots) and ending (bottom horizontal plots) in a specific genome position. (C) Shows the fraction of all reads with recombination junctions that have a TRS, pseudo-TRS or no TRS in the read sequence within 15bp of the junction normalized by the total number of reads with recombination junctions. A pseudo-TRS is defined as a hexamer that differs from the TRS sequence (ACGAAC) by one nucleotide. (D) Shows the fraction of all reads with recombination junctions that have start and end position within 15bp of a TRS-L and TRS-B, respectively (Canonical & alternative sgmRNAs), DVGs with the start position within 15bp of a TRS-L, DVGs with the end position within 15bp of a TRS-B, and DVGs with start and end positions outside of 15bp of a TRS-L or TRS-B, normalized by the total number of reads with recombination junctions. Bars show means and error bars show standard error of the mean for N=6. Statistical significance was determined by a Wilcoxon test and p values were adjusted using the Holm-Bonferroni method (* p < 0.05, ** p < 0.01, *** p < 0.001).

sgmRNA formation involves pairing of the nascent anti-TRS-B with TRS-L in the genomic template [12,23,24]. We hypothesized that the E- mutant might be more permissive to mispairings, so that a fraction of the observed DVGs could potentially result from pairing of a TRS with hexanucleotide elements acting as pseudo-TRSs (psTRSs). We focused on psTRSs sharing five of the six nucleotides of the SARS-CoV-2 core TRS (ACGAAC) [37,38] and searched all junction-containing reads for psTRSs within ±15 nt of the junction. The abundance of these reads was significantly higher in E- than P100 (**Fig. 5C**). If psTRS junctions originate from mispairing with a true TRS, this would predict psTRS reads carrying either the upstream region of the TRS-L or the downstream region of any of the TRS-B, but not both. Indeed, we found that in E- there were significantly more reads with only downstream TRS-B or only upstream TRS-L sequence compared to P100 (**Fig. 5D**).

We next sought to challenge this observation experimentally. The majority of DVGs occur at a very low frequency, rendering them inaccessible to experimentation (Fig. 5A, Fig. 5B). When considering junctions with longer gaps (i.e. junctions that do not plot to the diagonal in **Fig. 5A** and **Fig. 5B**), however, we identified a relatively abundant junction as a candidate for targeted analysis. The position was 69 I 15778 (start position I stop position), corresponding to the TRS-L and a psTRS, AAGAAC. The nucleotide directly upstream as well as five consecutive nucleotides downstream of the psTRS motif match the corresponding TRS-L context, potentially explaining the high abundance of this DVG transcript (**Table 1**). The DVG_69 – 15778_ junction was overrepresented more than 7-fold in E- compared to P100 (0.0044% and 0.0006% of mapping reads, respectively). When normalizing against only recombinant reads, it was overrepresented approximately 14-fold in E-. In both genomic backgrounds, we introduced synonymous changes into the psTRS to include two additional mismatches (**Table 1**). Cells infected with these viruses did not show any detectable DVG_69 – 15778_, supporting the conclusion that generation of DVG_69 – 15778_ directly depends on the presence of the psTRS.

**Table 1:**
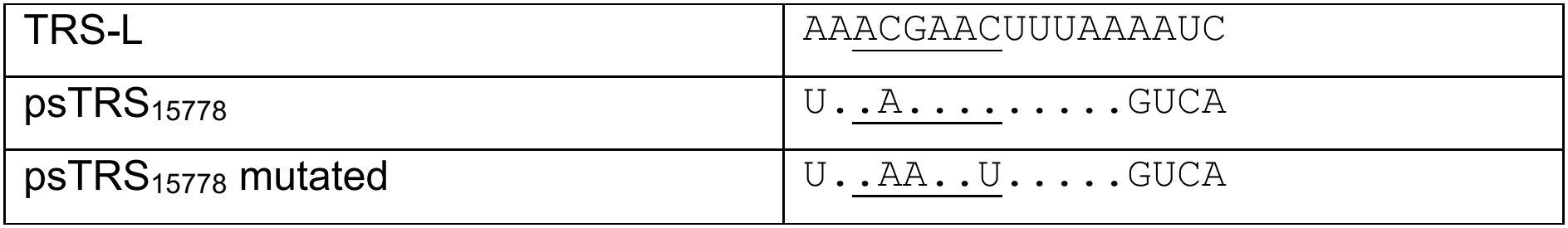
Region of high similarity between psTRS15778 and TRS-L sequence. The core TRS motif is underlined. psTRS_15778_ mutated is a full genome mutant introducing two additional mismatches in the coreTRS motif, as indicated.

Although E- has a lower overall recombination frequency, it appears more permissive to slightly mispaired RNA hybrids in the initiation of recombinant transcripts. To experimentally probe this concept, we aimed to correct or move the mismatched position in the psTRS core motif located at position 15778. However, the psTRS is located in an essential and conserved RdRp coding region. All mutants generated for this purpose were non-viable. We hence changed our strategy and instead modified the TRS-B of ORF7a that is not overlapped by coding sequence.

As ORF7a is an accessory ORF that is dispensable in cell culture [24], we hypothesized it might be possible to turn the canonical TRS-B of ORF7a into a psTRS by introducing single mismatches. We successfully rescued two variants of such viruses in both P100 and E- genomic backgrounds, with mismatches in the first or second position of the core TRS motif, respectively, termed MM1 and MM2 (**Fig. 6A**). Variants with mutations in other positions did not yield viable virus. We infected cell cultures and analyzed resulting total RNA by ViReMa. In P100 and E- virus, mutational ablation of the TRS (TRS7aAbl, **Fig. 6A**) led to a complete loss of ORF7a sgmRNA transcripts.

**Fig. 6:**
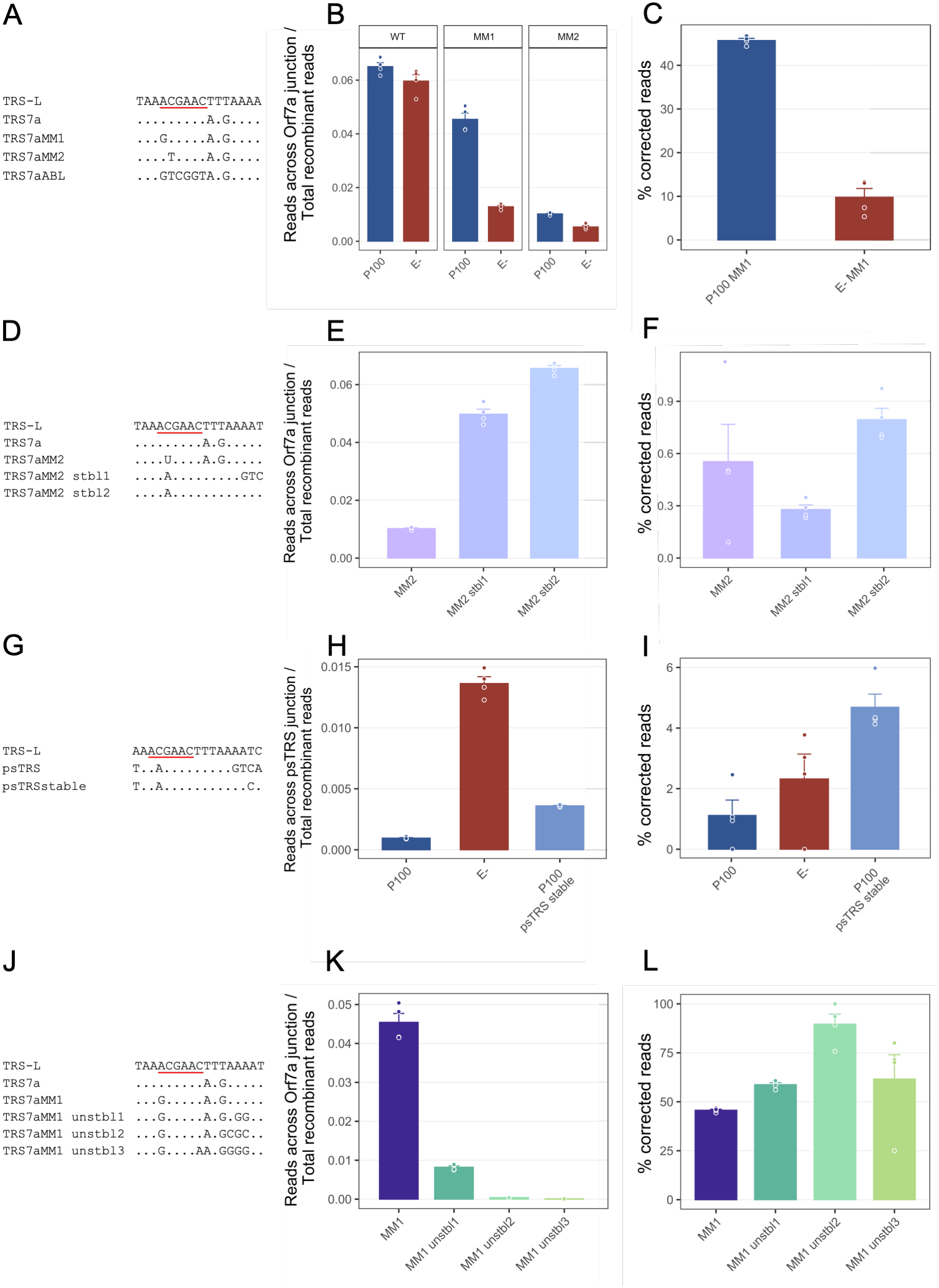
Expression of transcripts as a function of mismatch position and hybrid length and stability. (A) Alignment of the region surrounding the TRS-L and the TRS-B of Orf7a with and without modifications. The core TRS motif is underlined. (B) Reads across Orf7a junction normalized by the total number of recombinants for P100 and E- without additional modification (WT), and with introduction of a mismatch in position 1 or 2 of the coreTRS (MM1 and MM2, respectively). (C) Fraction of corrected reads across Orf7a junction for P100 and E- MM1. (D) as in (A), with the additional modifications for hybrid stabilisation. (E) and (F) as in (B) and (C) for P100 MM2 with the additional stabilizing mutations indicated in (D). (G) Alignment of the region surrounding the TRS-L and the psTRS in position 15778, with and without stabilizing modification. (H) and (I) as in (B) and (C) for P100, E-, and P100 with the additional stabilizing mutations indicated in (G). (J) Alignment of the region surrounding the TRS-L and the TRS-B of Orf7a with MM1 and additional destabilizing mutations. (K) and (L) as in (B) and (C) for P100 MM1 and P100 MM1 with additional destabilizing mutations as indicated in (J). (B), (C), (E), (F), (H), (I), (K), (L): Bars are mean, error bars standard error of the mean, dots individual replicates.

Both mutations caused a reduction in ORF7a transcript abundance. For the wild type TRS and the MM2 mutant, transcript abundance was slightly higher in P100 than the E- variant. For the MM1 mutant, this difference was even more pronounced, with approximately 3.5-fold more transcript in P100 over E- (ORF7a reads accounting for 4.54% vs 1.29% of all recombinant reads, respectively, **Fig. 6B**).

We analyzed the fractions of apparently corrected reads among all reads spanning the sgmRNA–ORF7a junction. For MM1 this fraction was approximately 4.5-fold higher in P100 than E- (45.7% vs. 9.78% corrected transcripts). Apparently corrected transcripts remained detectable in E- corresponding to the residual error correction activity of D90A/E92A full viruses that has been observed in biochemical studies [25, 39, 40, 41].

The MM2 mutation led to a considerably stronger reduction of transcript levels and there was no clear difference in the fraction of apparently corrected reads between P100 and E-, with less than 1% of reads corrected in both backgrounds.

### Error correction outcome is modulated by hybrid stability

We suspected that insufficient hybrid stability might prevent error correction in the MM2 mutant. An unstable upstream hybrid might cause loss of the priming complex in the process of RTC backtracking. We considered whether this might be the mechanism by which ExoN suppresses aberrant transcripts. To test this, we built variants of MM2 with a stabilized hybrid (**Fig. 6D**). To achieve comparability with the DVG junction, we mutated the ORF7a TRS so that the resulting variant closely resembled psTRS_15776_ (TRS7a MM2stbl1). In another variant, we introduced additional stabilizing mutations making the upstream hybrid even longer and more stable (TRS7a MM2stbl2).

The stabilized mutants showed increased expression of ORF7a sgmRNA, reaching the levels of the unmodified TRS (**Fig. 6E**, compare **Fig. 6B**). This indicates that hybrid stabilization contributes to transcript abundance. The most stabilized version also showed an increased fraction of corrected reads, but this fraction remained below 1%, far lower than the level in MM1 at almost 45.7% (**Fig. 6C, F**). This leaves open whether error correction is directly involved in transcript suppression, as the higher transcript level may be merely caused by more efficient initial hybrid formation. Unfortunately, we could not rescue an error-prone virus to determine the contribution of ExoN to transcript suppression. However, we could compare the same scenario for DVG_15788_. Here, P100 suppressed the psTRS_15788_ transcript ca. 14-fold (**Fig. 6H**). Strikingly, the error-prone virus had a higher fraction of apparently corrected reads than P100. This raises the possibility that in P100, error correction itself might cause transcript suppression, such as through induction or maintenance of backtracking. Backtracking might then cause hybrid resolution and transcript loss, reducing the fraction of reads with corrected errors in P100.

We also stabilized the upstream hybrid in psTRS_15788_. We successfully rescued a stabilized mutant with three silent changes upstream of the psTRS (**Fig. 6G**). Stabilization again led to an increase of transcript abundance. The stabilized P100 virus now achieved a higher correction fraction than E-, despite a still lower transcript abundance (**Fig. 6H/I**). This suggests that a longer upstream dsRNA hybrid might prevent hybrid loss during ExoN-induced or ExoN-maintained backtracking. Overall, the level of corrected reads remained in the low range resembling that in ORF7a MM2 rather than MM1, suggesting that increased hybrid stability does not fully restore the high apparent correction frequency observed with MM1 (**Fig. 6I**).

To better understand the importance of hybrid stability for the high apparent correction frequency observed with MM1, we built three variants of TRS7aMM1 that would shorten and destabilize the upstream dsRNA hybrid (**Fig. 6J**). Transcription of ORF7a sgmRNA indeed declined with decreasing hybrid stability (**Fig. 6K**). However, the fraction of corrected reads remained high and even increased through the second level of destabilization. Even with strong destabilization and markedly reduced transcript abundance, the fraction of apparently corrected reads remained high (**Fig. 6I**). Of note, this variant shortened the natural TRS length by one bp, restricting the available length for backtracking below the natural length.

We reasoned that the high error correction rate in the MM1 mutant might result from a fundamentally different mechanism of ExoN engagement. The model of Malone et al. proposes that backtracking exposes the nascent minus-strand 3′ end through the NTP-entry tunnel, potentially facilitating proofreading [15]. However, ExoN preferentially processes duplex RNA, with considerably lower activity on single-stranded substrates [18,19], and it remains unknown how the extruded 3′ end is transferred to ExoN. Backtracking is generally thought to be a stochastic, thermodynamically influenced process rather than an actively driven movement, and we considered whether the the intact CG-pair in MM1 (as opposed to MM2) might energetically disfavour a backtracking movement that would require the disruption of this pair. We reasoned that in this case there might be a secondary mechanism allowing the mismatched nucleotide to reach the ExoN active site via the dsRNA exit tunnel and thus remain in the form of dsRNA.

We considered it necessary to examine this idea in the E- background, in which the nsp10/nsp14 proteins remain encoded but the ExoN active site is disrupted. Although these variants were difficult to rescue, we obtained one live virus with the TRSstble2 mutation in E- background. Despite low transcript abundance, we were able to sequence five TRS7a transcripts from this virus. Four of these five transcripts were apparently corrected. Given the small number of transcripts and the lack of a direct measurement of residual nuclease activity, this observation does not establish the biochemical origin of correction. However, the observation would support a direct-access model for MM1, in contrast to the similar low correction fractions in MM2 in both backgrounds.

Because we could not rescue any recombinant virus with mutations in position 3 of the TRS, we aimed to address the relevance of the CG pair through macroevolutionary analysis. Under our model, DVGs arising from mismatches at TRS position 1 would be promoted, while DVGs arising from mismatches at the 2nd and 3rd position of the core TRS would be effectively suppressed by ExoN. PsTRSs with a mismatch in position 2 or 3 might thus be tolerated in virus populations, whereas psTRSes with mismatches in other positions might be detrimental and selected against. We analyzed all available reference genomes for the four groups of betacoronaviruses that use the same, canonical A<u>CG</u>AAC motif (Sarbecoviruses, Hibecoviruses, Nobecoviruses, and Merbecoviruses), and counted how often psTRSs with a mismatch in the 1st, 2nd, 3rd, 4th, 5th or 6th position occur. As a control, we analysed all available reference genomes from alphacoronaviruses, as their core TRS motif ‘ACTAAAC’ does not feature a CG-pair. Moreover, the core TRS motif of Embecoviruses of the genus Betacoronavirus, ‘TCTAAAC’, closely resembles that of alphacoronaviruses and does not feature a CG-pair either, so that Embecoviruses can function as a within-genus control. We searched all genomes for psTRSs (i.e. sequences that share n-1 nucleotides identity with the coreTRS motif of length n) and sorted them according to the position of their mismatch with the core TRS motif. **Fig. 7** shows the counts of psTRSs by position of the mismatch. Indeed, for all viruses with the canonical A<u>CG</u>AAC motif, psTRSs with mismatches in position 2 or 3 occur more frequently than psTRSs with mismatches in other positions. Under our model, these motifs would resemble the MM2-like phenotype and their associated transcripts would be suppressed by ExoN. While it does not establish an underlying selective mechanism, the sequence distribution is consistent with this interpretation.

**Fig. 7:**
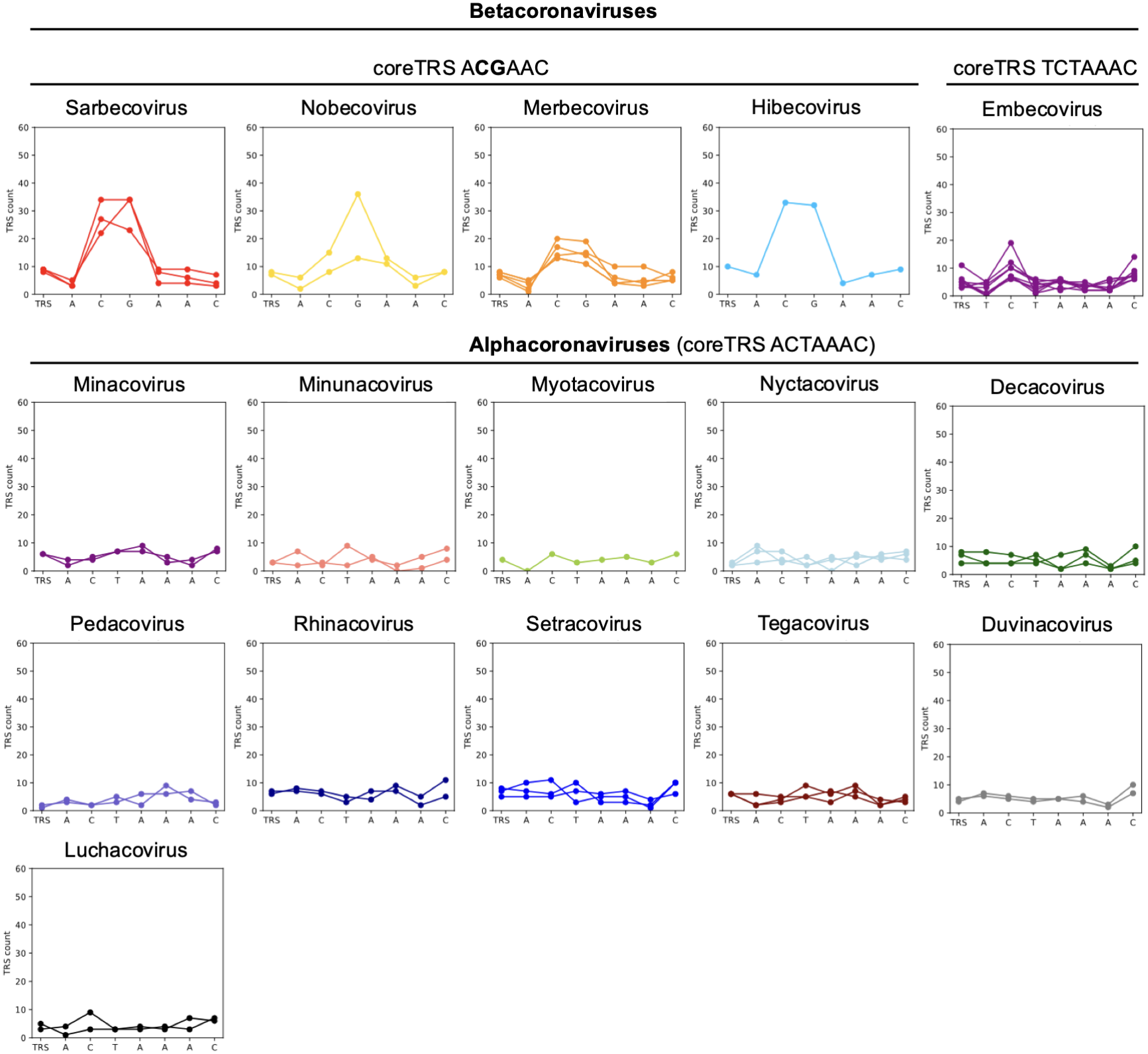
Presence of psTRSs in the genomes of different CoV genera. Available reference genomes for the indicated subgenera were downloaded from NCBI, and psTRSs were sorted according to mismatch position and counted. X-axis indicates the mismatch position, and y-Axis the count of psTRSs with a mismatch in this position. “TRS” indicates the count for (correct) TRS motifs in the respective genomes.

## Discussion

The present study interrogates functional links between error correction and recombination in CoV. An ExoN D90A/E92A active site mutant showed an increased mutation rate with accelerated fitness gain under selective pressure, but a reduced frequency of viable recombinants. At the sgRNA level, it showed a reduced recombinant junction frequency but an increased junction diversity with more DVGs. Together, these observations support a role for ExoN in maintaining replication fidelity and regulating the outcome of intra-genome recombination in favor of canonical discontinuous sgmRNA synthesis, limiting deleterious recombination outcomes. Our approach using a fitness-enhanced viral backbone has enabled mutational studies previously impossible on ExoN-inactivated virus. On this basis we obtained functional insight into regulatory sequence motif utilization and error correction that suggest two potentially different ways in which RNA is accessed by ExoN, complementing the emerging but partly unresolved concept of CoV proofreading function.

### Fidelity, population bottlenecks and the recovery of viable recombinants

The mutator phenotype observed in E- is consistent with earlier studies in MHV and SARS-CoV [2, 29]. It also complements the recent demonstration by Anderson-Daniels et al. that SARS-CoV-2 ExoN active-site mutants can be viable despite substantial defects in fidelity, replication and fitness [22]. We and others have previously undertaken unsuccessful attempts to recover ExoN- viruses based on wild type virus and standard cell culture conditions [25]. The necessary replication level to enable ExoN virus survival was achieved by viral adaptation in the present study, or by employment of highly permissive cell cultures as in [22]. This does not contradict the earlier assessment that ExoN function is indispensable for viral replication [25]. In live D90A/E92A mutants of SARS-CoV-2 ExoN, as well as in homologous enzymes from other CoV, there is residual biochemical activity [25, 39, 40, 41]. This residual activity might be essential for replication, and it would be consistent with the activity-threshold model proposed by He et al. [41].

The low fitness of E- virus makes it difficult to work with these viruses in the laboratory, such as by cloning and analyzing virus following plaque preparation. Also, selecting virus under sub-inhibitory drug doses becomes impossible because of the high drug sensitivity and loss of cytopathogenic effect caused by ExoN inactivation. Only through cell culture adaptation with fitness increase has this become possible.

Of note, the drugs used in our selection experiments do not mechanistically interfere with the process of base incorporation or excision, acting via complex (Nsp1-centered) virus-host interaction and protease inhibition. Together, the virus and drug properties in the present study enable functional evolution studies on live E- virus. A lack of such studies has left persistent gaps in our understanding of CoV evolution. The CoV literature broadly assumes that recombination is a special driving force behind CoV diversity and host switching. However, these assessments are based on macroevolutionary observations that represent an often undersampled cross-sectional outcome of complex evolutionary changes that include but transcend the defined mechanisms studied in experimental approaches.

Functional studies of live viruses are critical because they focus on homologous recombinants that can rapidly become dominant at the population level, thus having a relevant influence on macroevolution. In contrast, transcriptome analysis can barely capture homologous (live) recombinants. Using live marker virus experiments, we could show that homologous recombination is genetically linked to ExoN function. Critically, this link persists even under treatment with HTAs, a complex selective regimen deemed to favor recombination, and that indeed causes an increased rate of adaptive selection of recombinants in ExoN-active virus.

In contrast, the virus with reduced ExoN activity achieved adaptation to the same pressure via a different evolutionary trajectory. This highlights that recombination is employed as an evolutionary means to combine fitness-increasing mutations in recombination-proficient virus. The role of ExoN as a unique limiter of mutant supply (avoiding error catastrophe vis a vis RdRp error rate and genome size) raises the question whether its concomitant support of recombination might compensate a limited adaptive potential. The structural model of backtracking offers an interesting possibility: if proofreading relies on error recognition through ExoN and the induction of backtracking to resolve the mismatch, every error correction event would open a short window of opportunity for recombination to occur. As the single-stranded nascent RNA protrudes from the RTC during backtracking, it might hybridize with an alternative template, forming a sufficient priming complex for template switching and RNA synthesis on the new template. Under this model, one would expect recombination breakpoints to be more frequently found in parts of the genome where backtracking more commonly occurs, such as around TRSes and psTRSes. It might even be tempting to speculate that the relatively high abundance of AXGAAC and ACXAAG psTRSes in the genomes of several groups of Betacoronaviruses links to a potential function as breaking points for recombination. To approach such hypotheses experimentally, long-read sequencing or plaque isolation would need to be combined with a virus carrying numerous silent marker mutations at a fixed interval throughout the genome. While such experiments go far beyond the scope of the present manuscript, they provide a promising avenue for further studies.

### TRS context and mismatch position constrain the fate of transferred RNA

Genetic studies have established the importance of pairing between anti-TRS-B and TRS-L, together with contributions from the core sequence and its flanking context [23, 24]. In the present study, the high replicative fitness of the employed viruses enabled genetic studies even in an E- background, directly addressing DVG formation. Here, the disruption of a psTRS removed all detectable RNA carrying the corresponding junction, confirming that DVGs arise like sgmRNAs.

Furthermore, the emulation of a psTRS through modification of canonical TRS7a provides insight into the process of DVG formation and its suppression by ExoN function. TRS7aStbl1 emulates the DVG-associated psTRS including 1 nt upstream and 5 nt downstream sequence, their crucial difference being that TRS7aStbl1 is in an appropriate TRS context. Its tenfold higher normalized transcript frequency reveals the importance of context for transcript formation.

Interestingly, there were two fundamentally different phenotypes in error correction fraction: The MM1 mutant had error correction fractions above 50%. The MM2 mutant and the similar psTRS15776, with its mutation also in position 2, ranged around 1-2%. The stabilization experiments on MM2 and psTRS_15778_ reinforce the existence of two distinct phenotypes by increasing transcript accumulation without reproducing the high corrected read fraction of MM1. Conversely, MM1 destabilization sharply reduces transcript abundance while leaving the corrected read fraction high. These two phenotypes enable an interesting model for different modes of ExoN engagement.

Backtracking exposes the nascent RNA 3′ end through the nsp12 NTP-entry tunnel, while nsp13 adopts alternative conformations associated with elongation or backward movement [15, 16]. Engagement of the downstream non-template RNA by the second helicase supports rapid forward synthesis [14]. These findings place helicase switching at the center of the transition between continuous synthesis and RNA-end processing [12].

Rakib et al. further demonstrated helicase-dependent template switching followed by copy-back synthesis, requiring ATPase activity and a downstream RNA duplex [42]. Although this differs from canonical leader–body transfer, it provides functional support for a backtracking-associated switching pathway. The isolated core TRS did not increase reversal probability in their system, reinforcing the importance of context beyond the core sequence. Because their reconstituted reaction lacked ExoN, its contribution needs not be initiation of switching itself, but regulation of the intermediate and its subsequent fate.

From these studies, amended by our results, emerges a two-stage model of subgenomic transcript formation and suppression. Primary backtracking exposes the nascent anti-TRS-B and permits pairing with TRS-L [15, 16]. A mismatch in the newly formed priming hybrid then favors a second processing step involving ExoN and, potentially, further nsp13-driven backtracking that itself may be activated or facilitated by ExoN engagement. Processing can restore an extendable terminus or disrupt the short hybrid and terminate synthesis. In this model, the same ExoN-associated pathway supports productive recombination while suppressing poorly paired intermediates.

Which outcome prevails depends on hybrid stability and RNA-end accessibility: First, a sufficiently persistent hybrid can remain associated during processing and resume synthesis after correction. A short or unstable hybrid is more likely to dissociate, suppressing the corresponding transcript. This explains how active ExoN could rescue transcription at a canonical TRS while reducing transcription from a psTRS. Hybrid instability also explains why a low fraction of corrected reads can occur at a site with strong transcript suppression, as hybrid loss might have occurred before successful error correction.

RNA-end accessibility provides a second determinant. ExoN structures show recognition of a duplex terminus with the mismatched nucleotide presented to the catalytic site, and biochemical experiments demonstrate renewed polymerase extension after ExoN processing [18, 19]. The MM1 phenotype suggests that some termini are particularly accessible to this limited repair. One possible route is capture of a partially disengaged duplex end near the polymerase’s duplex exit, before extensive extrusion through the NTP-entry tunnel. An MM2-like intermediate may require additional rearrangement, during which its short priming hybrid is more readily lost. Residual activity in E- could therefore support correction in the first setting while being insufficient in the second. The precise RNA hand-off remains unresolved, with both local rearrangement and transfer to an ExoN associated with another RTC providing possible geometries [20]. ExoN might regulate the return of backtracked and template-switched complexes to productive synthesis, and the surrounding RNA determine whether the intermediate survives. This results in suppression of aberrant recombination products, linking proofreading to transcript selection without requiring separate biochemical functions for each outcome.

## Methods

### Cell culture

Vero E6 cells, Calu-3 cells, A549 cells, and BHK-J cells were maintained at 37°C and 5% CO2 in Dulbecco’s Modified Eagle’s Medium (DMEM) supplemented with 10% Fetal Bovine Serum (FBS) and subcultured at a suitable ratio at 70-90% confluency.

### Adaptive passaging

Sub-confluent Vero E6 cells were infected at an MOI of 0.01 in a 24-well format. When CPE was clearly visible (early passages: after 48-72 hours, latest passages: after 24 hours) supernatant was collected, cleared by centrifugation, and diluted at a ratio of 1:1,000. Fresh sub-confluent Vero E6 cells were infected with the diluted supernatant. Passaging was continued for 100 passages.

### Recombinant viruses

Recombinant viruses were generated using a TAR-cloning based reverse genetics approach adapted from [46]. Briefly, a set of primers was designed to amplify the full genome of the target virus in fragments of approximately 3 kilobases (kb) in length. Highly transformable S. cerevisiae strain VL6-48N was rendered transformation competent as described in [47] and frozen. For assembly of the infectious clone, a linearized pCC1 vector as well as the generated SARS-CoV-2 fragments were transformed into the yeast cells using the Lithium Acetate transformation method detailed in [46], and the yeast was grown on selective agar plates. Colonies were screened for presence of assembled plasmids by PCR. For positive colonies, plasmids were then extracted from the yeast using the crude yeast preparation method described in [46] and electroporated into E. cloni 10G Elite electrocompetent cells. Bacteria were grown in selective LB medium at 32°C for up to 30 hours, and plasmids were isolated with the High-Yield Large Plasmid miniprep kit. Plasmid sequences were confirmed through Oxford Nanopore sequencing and then subjected to EquiPhi29 random-site preamplification. The amplified product was linearized with EagI-Hf, purified, and in vitro-transcribed (mMessage mMachine T7). Up to 5µg of transcript were electroporated into 1x10^7^ BHK-J cells and the supernatant was transferred to subconfluent Vero E6 cells at 24 and 48 hours post electroporation. Cultures were monitored for CPE, and at 70% CPE supernatants were collected and purified through Vivaspin columns. Titers were determined in pfu/mL through standard plaque assays.

### Standard plaque assays with viscous overlay

Standard plaque assays were used to determine titers of virus stocks and supernatants. Vero E6 cells were seeded at 1.5x10^5^ cells per well in a 24-well tissue culture treated plate 24 hours prior to infection. Cells were washed once with DPBS and infected in duplicates with 200µl of 10-fold serially diluted virus samples. After 1 hour of incubation at 37°C, 5% CO2, inocula were aspirated and 500µl of a viscous overlay (1.2% Avicel in DMEM supplemented with 10% FCS) was added to the wells. Plates were incubated for 3 days, fixed in 4% formaldehyde and stained with crystal violet. Plaques were counted from wells with a limited number of distinct plaques (usually between 5 and 50), and titers were calculated.

### Growth kinetics

Vero E6 cells and A549 cells were seeded to 24-well-plates at 1.5x10^6^ cells/well 24 hours prior to infection. Calu-3 cells were seeded to 24-well-plates at 3x10^6^ cells/well 24 hours prior to infection. For infection, all cells were washed 1x with DPBS and virus dilutions were added at the indicated MOI. Plates were then incubated for 1 hour at 37°C, 5%CO2, after which virus dilutions were removed, cells were washed 2x with DPBS, and DMEM supplemented with 2% FCS was added to all wells. Samples were taken immediately and 8, 24, 48 and 72 hours after infection, and infectious virus particles were quantified by standard plaque assays.

### Live plaque assay with solid agarose overlay

Plaque assays with a solid agarose overlay were used whenever plaques were to be isolated through picking. Vero E6 cells were seeded at 5x105 cells per well to tissue culture treated 6-well plates one day prior to infection. Cells were washed 1x with DPBS and infected with 800µl of 10-fold serially diluted virus samples. After one hour of incubation at 37°C, 5% CO2, inocula were removed and 2ml of a solid overlay was added to each well (1:1 mixture of 2% agarose and 2x concentrated DMEM without phenol red and supplemented with 20% FBS, warmed to 42°C). Plaque assays were left at room temperature for approximately 15 minutes or until overlays solidified, and then transferred to the incubator. After 2-3 days of incubation at 37°C, 5% CO2, plaques were stained by adding a second solid overlay with neutral red (1:1 mixture of 2% agarose and 2x concentrated DMEM without phenol red and supplemented with 20% FCS, Neutral red at a final concentration of 0.01%, warmed to 42°C) followed by another 24 hours of incubation.

### Plaque picking

After staining with a solid neutral red containing overlay, plaques were visible to the naked eye. Distinct plaques were picked by going through the agarose overlay with a pipettor with a 1ml tip (Biosphere) that was slightly twisted at the bottom of the cell culture plate. The tip was then removed from the agarose overlay, with a small amount of agarose remaining stuck in the pipette tip. The collected material was transferred to a microtube or well of a cell culture plate and resuspended in DMEM supplemented with 2% FCS by pipetting up and down several times.

### Estimation of the error rate

To estimate the error rate of P100A and P100A ExoN1, we adapted a protocol described by Eckerle et al. [29]. Briefly, recombinant virus was rescued as described above. The obtained p0 virus stocks were subjected to live plaque assays and a single plaque was picked and inoculated into a T25 flask of freshly seeded Vero E6 cells. After three days of growth, the resulting virus populations were collected and again subjected to live plaque assays. From these, a total of 10 individual plaques were picked and expanded as described above. When all wells showed clear CPE (usually after 48-72 hours of growth), RNA was extracted from the supernatant and Illumina sequencing was carried out by an external provider. Consensus sequences of all 10 plaques were mapped against the original sequence of the plasmid used for generation of the p0 stock, and mutations were identified by visual inspection. Following Eckerle et al. [29], we only considered point mutations that were unique to the individual plaques for the estimation of the error rate.

### Recombination Assays

Vero E6 cells were seeded to 24-well-plates at 1.5x106 cells per well 24 hours prior to infection. Cells were washed 1x with PBS and infected with the respective virus dilutions at an MOI of 4 each. After one hour of incubation at 37°C, 5% CO2, cells were washed vigorously three times with DPBS, and 500µl of the respective growth medium with or without drug was added. For normalization purposes, samples were taken every two hours from 16 to 24 hours post infection, and the number of genome copies per µl was estimated through qPCR. For all further steps, samples with similar titers were chosen. These were subjected to live plaque assays with a firm agarose overlay, and up to 100 distinct plaques were picked and expanded by inoculation into a well of a 48-well-plate with freshly seeded Vero E6 cells. When most of the wells showed clear CPE, samples were taken, and after RNA extraction, qPCR was used to determine the presence or absence of one or both marker mutations.

Therefore, we designed sets of primers and probes in which the sense primer binds so that its 3’-end meets the position of the engineered marker mutation. We designed a qPCR assay each for the first and second marker position and for the wild type and marker sequence respectively. Assays for first and second marker position were duplexed, whereas assays for wild type and marker sequences were run as two separate qPCRs.

Subsequently, marker presence was determined for every plaque by comparison of ct-values at the two marker positions. A marker mutation was considered to be present if the assay with the respective marker sequence in the sense primer yielded the lower Ct-value, and considered to be not present if the assay with the wild type sequence yielded the lower Ct-value. Samples were excluded from analysis if both assays for one marker position yielded similar ct-values (ΔCt < 3), as we considered this to be suggestive of cross-contamination between plaques. Plaques that had either only the first or only the second marker mutation were considered recombinant.

### Bottleneck passaging

To initiate this experiment, monolayers of Vero E6 were infected in a 24-well with either P100 or E- at a MOI of 0.1 and the infected cells were treated with mock treatment or CsA and Ntv at their respective IC90. After 48h of incubation, the supernatant from all 18 wells was collected (2 viruses x 3 treatments x 3 replicates). The supernatants were then subjected to live plaque assays and we picked and expanded up to 20 individual plaques per supernatant as described above. We then infected freshly seeded wells of a 24-well-plate with Vero E6 cells as follows: All medium was removed from the wells, cells were washed once with DPBS, and growth medium with the respective drugs was added. We then transferred supernatant from 1, 2, 5 or 10 expanded plaques to the prepared wells so that the volume of transferred material added up to 50µl (i.e. we transferred 50µl of 1 expanded plaque or 25µl each of two expanded plaques or 10µl each of five expanded plaques or 5µl each of 10 expanded plaques). Plates were incubated at 37°C, 5% CO2, for 48 hours. From this point on, we continued passaging with 72 independent passage lines (2 viruses x 3 treatments x 3 replicates x 4 different bottleneck sizes). Therefore, we collected the supernatants, conducted plaque assays, picked 5-20 plaques, expanded them, and transferred the respective volumes of the adequate number of plaques to the next passage. We continued passaging this way until 6 bottleneck transfers were completed.

### Competition Assays

Vero E6 cells were seeded in 24-well plates one day prior to the experiment. Virus was diluted at the desired ratios in OptiPro™ serum free medium. Cells were infected at a total MOI of 0.1 and incubated for one hour at 37 °C, 5%CO_2_. Inocula were removed and fresh growth medium (DMEM + 2%FCS) (with the respective drugs at their IC_90_ where indicated) was supplied. Supernatant was sampled every 48 h and subsequently passaged on to fresh cells at a 1:500 dilution for the indicated number of passages. RNA was extracted from samples with a MagNAPure 96 (Roche) according to the manufacturer’s instructions. After reverse transcription of the target region, samples were subjected to Sanger sequencing (Microsynth Seqlab GmbH, 9436 Balgach, Switzerland)

### Analysis of intramolecular recombination

To evaluate the abundance and quality of subgenomic recombination products and defective viral genomes, we infected monolayers of Vero E6 cells with P100 or E- respectively. At ∼70% CPE, we lysed the cells and isolated the total RNA. RNA was then subjected to Illumina sequencing (Eurofins Genomics, Konstanz, Germany and BIH Core Facility Genomics, Berlin, Germany). The resulting reads were trimmed using AdapterRemoval (version 2.3.3) using parameters --qualitymax 41 --trimns --minlength 30 --trimqualities --minquality 2. Subsequently, reads were merged using flash (version 1.2.11) with parameters --max-overlap 300. We aligned the merged reads to the P100A reference genome using ViReMa (version 0.29) [35,36] using parameters -BED --p 4 --MicroInDel_Length 5 -ReadNamesEntry. In order to obtain the recombination junctions in BED file format as well as the original txt file format, the program was run twice, once with and once without the -ReadNamesEntry option. Samtools (version 1.21) was used to extract the number of mapped reads and coverage depth from the SAM file produced by ViReMa. To obtain the information about the recombination junction present in each read, we jointly analysed the information on recombination junctions in the original txt file format (ending in _Virus_Recombination_Results.txt), the BED file (ending in BED_Files/*_Virus_Recombination_Results.bed) and the SAM file produced by ViReMa. In doing so, we only considered reads that fulfilled the following criteria as valid recombination junctions: the CIGAR string contains Ns, the read contains only one recombination junction, the read is marked as ‘Deletion’ by ViReMa. Additionally, all resulting alignments were manually reviewed in Geneious Prime 2027.0.1.

We calculated the ‘Junction frequency’ as the total number of reads with recombination junctions divided by the total number of mapped reads, and the ‘Unique junction frequency’ as the number of unique junctions with the same start and stop positions divided by the total number of mapped reads.

Junctions with canonical and alternative sgmRNA and DGV were identified by assessing whether it started within 30bp of the TRS-L and ended within 30bp of a TRS-B. The recombination junction represented by the highest number of reads for each type of sgmRNA transcript was designated as the ‘Canonical sgmRNA’, the others as ‘Alternative sgmRNA’. Any other junction was designated as DVG. We then calculated the frequency of reads assigned to canonical or alternative sgmRNA or DVG divided by the total number of reads in recombination junctions. We also calculated the fraction of unique recombination junctions assigned to canonical or alternative sgmRNA or DVG divided by the total number of unique recombination junctions. Subsequently, we performed similar calculations, but separated the reads or junctions assigned as DVGs into whether either their start position was in the TRS-L or the stop position in a TRS-B.

Finally, we investigated whether any reads with a recombination junction contained a TRS sequence (ACGAAC), or a pseudo-TRS sequence within 15bp of the recombination junction. A pseudo-TRS sequence is defined here as any hexamer that differs one base from the canonical TRS.

We compared the calculated frequencies for P100A and ExoN1 using unpaired Student’s T-tests. Data analysis was performed in Python (version 3.10) and R (version 4.2.0).

## Data analysis and presentation

Data analysis was carried out in R (Version 4.2.1) and RStudio (Version 2022.02.3), using the tidyverse collection of R packages unless stated otherwise.

## Acknowledgements

This work was funded by the Volkswagen Foundation (Grant 96 694), by the German Federal Ministry of Education and Research through the German Centre for Infection Research (8040701710 and 8064701703), and EU Hera project Durable (101102733).

## Data availability

All data needed to evaluate the conclusions in the paper are present in the paper and/or the Supplementary Materials.

## Author contributions

SMM conducted experiments and analyses and co-wrote the paper. BM conducted analyses and co-wrote the paper. KF, ND, JIJM and JH conducted experiments. CD conceptualized and supervised the work and co-wrote the paper.

