## Supplementary material for "Linking recombination and error correction in Coronavirus replication"

**Suppl. Tab. S1: Fixation of mutations during adaptive passaging.** Nt and amino acid positions are given relative to the SARS-CoV-2 reference sequence.

| Nt exchange | Gene | Amino acid exchange |
| --- | --- | --- |
| A3015G | ORF1ab/nsp3 | D117G |
| C5986T | ORF1ab/nsp3 | Silent |
| T7343G | ORF1ab/nsp3 | S1560A |
| C8174T | ORF1ab/nsp3 | L1837F |
| C8988T | ORF1ab/nsp4 | S163F |
| C11070T | ORF1ab/nsp6 | A51V |
| C11195T | ORF1ab/nsp6 | L75F |
| T11468G | ORF1ab/nsp6 | F184V |
| C13676T | ORF1ab/ nsp12 | A88V |
| C14591T | ORF1ab/nsp12 | T393I |
| A16242G | ORF1ab/nsp13 | I20M |
| C17250T | ORF1ab/nsp13 | Silent |
| C19166T | ORF1ab/nsp14 | A394V |
| T19554C | ORF1ab/ nsp14 | Silent |
| T21446C | ORF1ab/nsp16 | I281T |
| T22249G | Spike | S247R |
| C22269T | Spike | Silent |
| C23549T | Spike | P681S |

| | | |
| --- | --- | --- |
| C23552T | Spike | R682W |
| T26249C | Envelope | F20S |
| C28329T | Nucleocapsid | S37L |
| C28329T | ORF9b | Q34stop |
